# Circulating immune cells from anti-PD-L1-treated tumor-bearing mice show altered engagement with tumor spheroids in a perfused *ex vivo* microfluidic system

**DOI:** 10.64898/2026.12.08.772401

**Authors:** Hwon Heo, Yeon Ji Chae, Dae Hee Kim, Dong-Cheol Woo, Kyung Won Kim, Yoonseok Choi

**Affiliations:** Department of Convergence Medicine, Asan Medical Center, University of Ulsan College of Medicine, Seoul, Republic of Korea; College of Pharmacy, Kangwon National University, Chuncheon, Gangwon-do, Republic of Korea; Department of Radiology, Asan Medical Center, University of Ulsan College of Medicine, Seoul, Republic of Korea; Medical Research Institute, Gangneung Asan Hospital, University of Ulsan College of Medicine, Gangneung-si, Gangwon-do, Republic of Korea

## Abstract

Immune checkpoint inhibitors (ICIs) are now causing a paradigm shift in cancer treatment. However, therapy resistance and immunity-related adverse events have hindered their further applications. To address these problems, further studies on the underlying mechanisms of immune checkpoint blockade is greatly needed. With regard to gathering information on the interactions between immune and tumor cells, the development of a platform for the real-time imaging of such interactions would be very useful. Here, we describe a microfluid-based *ex vivo* platform for monitoring these cell interactions. For the recapitulation of engagement between immune and tumor cells, tumor cell (MC38) engraftment into mice, anti-PD-L1 antibody (PL110) administration, and the generation of a polydimethylsiloxane (PDMS)-based microfluidic device containing the MC38-spheroid-derived tumor niche were sequentially carried out. After peripheral blood mononuclear cells (PBMCs) collected from tumor-bearing mice had been applied to the PDMS chip, the anti-cancer efficacy and duration of immune and tumor cell engagement were assessed over time. We observed significantly reduced tumor size and intensity on the TUNEL assay, confirming the inhibition of tumor growth in the PL110-administered group compared with that in the control. We also observed significant increases of the duration of engagement between immune and tumor cells and the moving distances of immune cells in the PL110-administered group. We conclude that circulating immune cells recovered from ICI-treated tumor-bearing mice retain measurably altered behavior toward tumor cells ex vivo, and that tracking this behavior on chip may offer a blood-based functional readout of checkpoint blockade.

## Introduction

Immune checkpoint inhibitors (ICIs) are now being actively used against various types of cancer^1-3^. However, drug resistance, prediction of treatment outcomes, and immune-related adverse events remain as the key challenges for their further application^4-6^.

Where the response to checkpoint blockade is mobilized is still incompletely resolved. Antibody acting on tumor-infiltrating lymphocytes was long taken to be the dominant mechanism, but evidence has accumulated that circulating lymphocytes contribute substantially: T cell clones that expand in the tumor after treatment can be traced to blood and draining lymph nodes, and de novo priming of antigen-specific T cells continues in the periphery throughout the course of therapy^28^. Consistent with this, the functional state of circulating immune cells tracks clinical benefit. The cytolytic capacity of circulating immune cells was associated with response to anti-PD-1 in a phase II trial^29^; the tumor-killing activity of peripheral CD8 T and NK cells from patients with renal cell carcinoma differed between individuals in a way that mirrored differential sensitivity to PD-1/PD-L1 inhibitors^30^; baseline activation potency of blood CD8 T cells separated responders from non-responders in non-small-cell lung cancer^31^; and the response of circulating T cells to *ex vivo* stimulation was among the strongest predictors of benefit in a phase I trial of atezolizumab with stereotactic ablative radiotherapy^32^. Together these observations pose a direct question: does ICI treatment leave a functional imprint on circulating immune cells that can be read out by observing how those cells behave toward tumor cells?

Real-time imaging is the most direct way to ask such a question, because it reports what immune cells do rather than what they express^7^. Intravital imaging has been used to follow tumor-associated macrophages and to show that TLR7/8-agonist nanoparticles combined with anti-PD-1 enhance tumor killing ^8^, and to resolve the pharmacokinetics of anti-programmed death-1 monoclonal antibodies^9^. Those studies demonstrated the value of watching the response unfold, but the window chamber surgery and sustained anaesthesia they require make long, repeated observation difficult^26,27^.

Microfluidic lab-on-a-chip systems offer an *ex vivo* alternative in which the same events can be imaged continuously^10-12^, and the field has grown considerably since the present experiments were carried out^33-35^. Organotypic tumor spheroid platforms have matured from feasibility studies into assays used to screen combination and cell therapies^20,21,36-38^; patient-derived tumor-on-chip systems quantify anti-PD-1 responses directly from live imaging and advanced image analysis^39^; dynamic single-cell behavior on chip has been resolved at high throughput with probabilistic modelling^40,41^; platforms have been built to compare T lymphocytes drawn from different anatomical compartments^42^; and co-culture systems combining patient-derived organoids with autologous peripheral blood mononuclear cells (PBMCs) have been developed to probe systemic anti-tumor immunity^43^. In nearly all of these systems, however, the checkpoint inhibitor is applied to the culture *in vitro*. What is measured is therefore the acute action of the antibody on cells in a dish, rather than the state in which immune cells leave the circulation of a treated subject.

To our knowledge, immune cells exposed to an ICI *in vivo* and subsequently recovered from peripheral blood have not been applied to a perfused microfluidic tumor model, nor has their behavior toward tumor cells been quantified in that setting. The need for models incorporating circulating rather than tumor-resident immune cells was identified independently in the same period, with the use of non-tumor-infiltrating immune cells from companion blood samples proposed explicitly as a necessary next step^44^. Here we address that question in a deliberately simple system. Tumor-bearing mice were treated with an anti-PD-L1 antibody, PBMCs were isolated from their blood, and those cells were perfused over MC38 spheroids cultured in a single-channel polydimethylsiloxane (PDMS) device under continuous flow. Rather than scoring viability or secreted cytokines alone, we tracked individual PBMCs and measured how long they remained engaged with the spheroid surface and how far they travelled across it, treating immune-cell behavior itself as the readout of prior *in vivo* ICI exposure.

## Materials and Methods

### MC38 culture and the generation of EGFP-MC38

Mouse colon cancer cells (MC38) were purchased from the Korean Cell Line Bank (KCLB, Seoul, Republic of Korea) and cultured in Dulbecco’s modified Eagle’s medium (DMEM; GIBCO, Thermo Fisher Scientific, Waltham, MA, USA) supplemented with 10% (v/v) heat-inactivated fetal bovine serum (FBS; GIBCO) at 37ºC in a 5% CO∼2∼ humidified environment. For the generation of enhanced green fluorescent protein (EGFP)-expressing MC38 cells (EGFP-MC38), EGFP was transduced into the MC38. A total of 10^6^--10^7^ transduction units/ml of lentivirus was used and incubated in the culture medium for 6--10 h in the presence of 8 μg/ml polybrene (Sigma-Aldrich). Three days of transduction were followed by treatment of the culture medium with puromycin (10 ng/ml; Sigma-Aldrich) for 2 weeks, and cells expressing the fluorescent proteins were selected. For the formation of MC38 spheroids for on-chip cultivation, 1 × 10^4^ of EGFP-MC38 cells were seeded into a 96-well round-bottomed plate (Corning, Kennebunk, ME, USA) and cultured for 48 h. The optimal size of the spheroids was set by filtration through a 100 μm cell strainer (Falcon, Durham, NC, USA).

### Anti-PD-L1 antibody

A monoclonal anti-PD-L1 antibody (PD-L1 mAb; PL110) was generated as we described in our previous report^22^. To describe the method in brief, VH and VL domain-containing construct vectors (pCEP4-VH and pCEP4-VL) were generated and transfected into HEK293F cells using FectoPRO transfection reagent (Thermo Fisher Scientific). After 10 days of antibody production, supernatant containing the antibodies was harvested and purified using open-column chromatography. Antibodies were eluted with 50 mM citric acid, rapidly neutralized with 1 M Tris-HCl pH 9.0, and then dialyzed with PBS.

### Ethics of animal experiments

C57BL/6 mice (8 weeks old, male) were purchased from Orient Bio Animal Laboratory (Seongnam-si, Gyeonggi-do, South Korea). All animal experiments were performed in accordance with the guidelines of the National Institutes of Health and the recommendations of the committee on animal research at our institution. The animal protocols were approved by the Committee on the Ethics of Animal Experiments at Asan Medical Center (IACUC No. 2018-12-240).

### MC38 tumor engraftment model and PBMC isolation

MC38 tumor engraftment model mice were generated by the subcutaneous injection of 5 × 10^6^ MC38-EGFP cells into the right thigh. Tumor-bearing mice were randomly divided into control IgG monoclonal antibody- and 10 mg/kg PL110-treated groups (n = 6 for each group). Antibodies were dissolved in saline (0.1 ml) and injected intraperitoneally. PL110 or control mAb was first administered 1 week after tumor cell engraftment, when the tumor had reached approximately 5--6 mm in diameter and 70 to 130 mm^3^ in volume [tumor volume = length × (width^2^) / 2], and two more injections followed with 3-day intervals from the first day of PL110 administration. Mice were euthanized at 21 days after tumor cell engraftment. PBMCs were isolated from whole blood freshly obtained from MC38 tumor engraftment mouse models using density gradient separation (SepMate; Stemcell Technologies, Vancouver, Canada), following the manufacturer’s instructions.

### Flow cytometry for PBMCs

Collected PBMCs were resuspended in FACS buffer (2% BSA, 0.02% NaN∼3∼ in PBS), and stained with redFluor-conjugated anti-mouse CD3 antibody (Cell Signaling, Danvers, MA, USA), FITC-conjugated anti-mouse CD4 antibody (Cell Signaling), and FITC-conjugated anti-mouse CD8 antibody (Cell Signaling) with a dilution of 1:20. In addition, FITC-conjugated anti-mouse PD-1 antibody (Thermo Fisher Scientific) was used for staining PBMCs with a dilution of 1:10. After incubation with the antibodies, cells were washed with FACS buffer for 10 min twice at 4ºC. Flow cytometry data were acquired on a FACSCalibur flow cytometer (BD Biosciences, San Jose, CA, USA) and analyzed using FlowJo software.

### Microdevice design, fabrication, and microfluidic application

To simplify the structural organization of the tumor-resembling environment, we designed a single-channel microfluidic device with a single chamber for tumor spheroid culture (Fig. 1A). The chip was fabricated using soft lithography and made of poly-dimethylsiloxane (PDMS; Sylgard, Dow Corning Corporation, Midland, MI, USA) pre-polymer. PDMS was mixed with a curing agent (10:1 w/w ratio of PDMS to curing agent) and cast against a mold containing photolithographically patterned features. The size of the tumor culture chamber was 2 mm (width) × 1.5 mm (length) × 0.4 mm (height) (Fig. 1A). For bonding, a plasma cleaner (Harrick Plasma, Ithaca, NY, USA) was used to treat the surfaces of the PDMS microchannel and the compartments (the microchannel, tumor chamber, and slide glass) were brought in contact and incubated at 60 °C for 3 h to achieve permanent bonding. To make the tumor-containing environment, the chamber was coated with ECM-like mixture solutions (human fibronectin: 10 μg/ml, Thermo Fisher Scientific; human laminin: 10 μg/ml, Roche, Penzberg, Germany; human collagen type-IV: 8 μg/ml, BD Biosciences). Prepared MC38 spheroids were attached to the ECM-like coated bottom of the device for 5 h. Subsequently, microfluids were applied to the device and tumor spheroids were maintained by flowing culture medium through the upper microchannel. We connected a peristaltic pump with a flow rate of 0.1 rpm to the chip to make a closed circulation loop for PBMC circulation, and used two syringe pumps with a flow rate of 100 μl/h and a reservoir for medium exchange (Fig. 1B).

**Fig 1.**
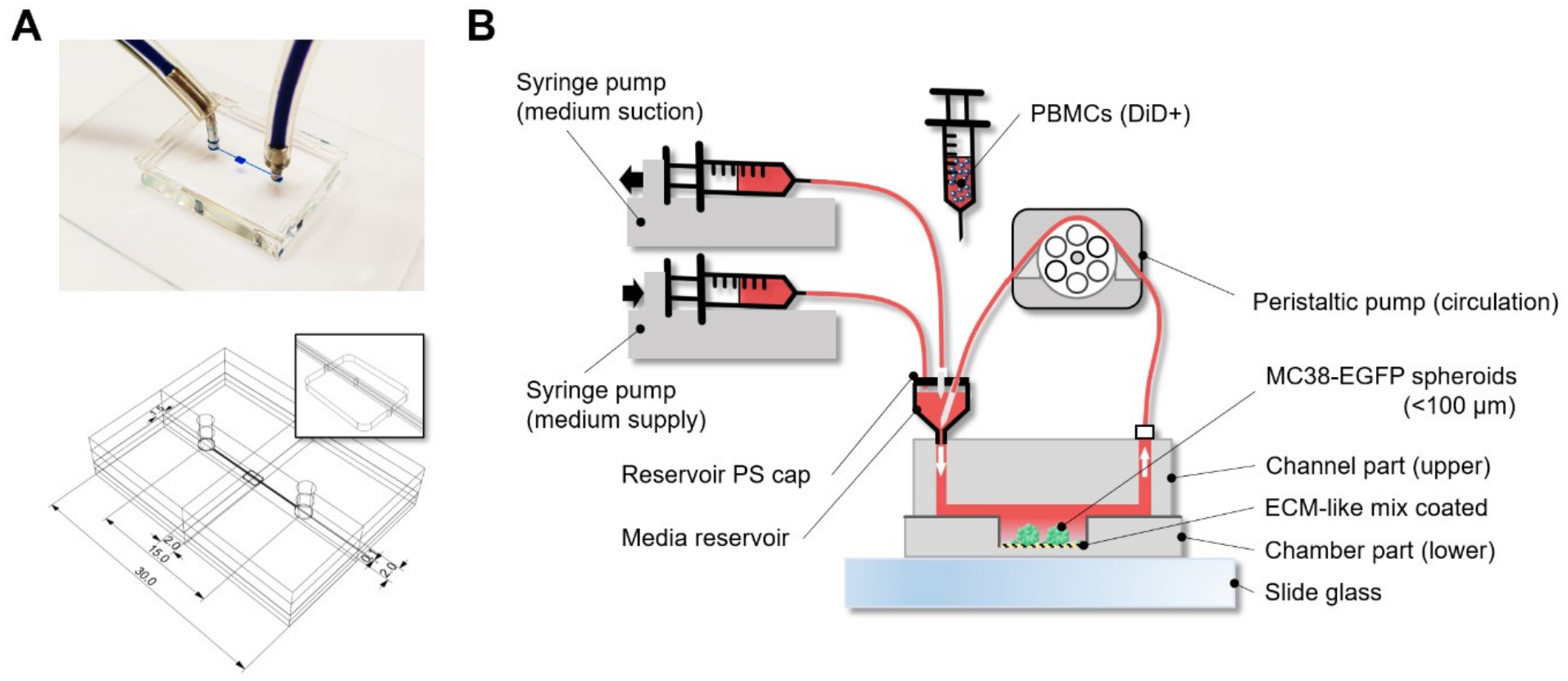
Microfluidic *ex vivo* platform for immune checkpoint blockade monitoring. A. Microfluid-based chip comprises the upper channel and the lower cell culture chamber. B. MC38 spheroids are embedded in the ECM-coated culture chamber. Syringe pumps were utilized for the medium exchange and the closed loop structure for PBMC circulation was recapitulated with the peristaltic pump. A reservoir stored the medium and PBMCs were inserted into it.

### Tumor spheroid and immune cell monitoring and TUNEL assay

Images of spheroid growth were acquired from the time point of spheroid attachment and for 40 h thereafter (12 frames/h). Collected mouse PBMCs (1 × 10^7^) were labeled with DiD-fluorescent dye (5 μl/ml; Thermo Fisher Scientific) for 30 min and loaded into the microchannel. The real-time monitoring data of MC38 spheroids and PBMCs were acquired under an LS620 microscope (Etaluma, San Diego, CA, USA) with a 10× objective lens. To detect apoptotic cells in MC38 spheroids, the TUNEL assay was performed using the *in-situ* Cell Death Detection Kit (Roche) and images were obtained with an Axiovert microscope (Carl Zeiss, Oberkochen, Germany). We conducted the experiments with a flow rate from the peristaltic pump of 0.1 rpm. Image quantifying analyses were performed with ImageJ software (National Institutes of Health, Bethesda, MD, USA).

### PBMC trafficking analysis

To analyze the moving tracks of DiD-labeled PBMCs on the MC38 spheroids, the 8-bit enhanced signal (DiD channel) extraction of single-target PBMCs from 408 frames per PBMC was performed. Then, the video file format was generated from 408 images at 5 frames/s using ImageJ. The generated video file was subjected to video tracking with EthoVision 3.1 software (Noldus Information Technology, Wageningen, The Netherlands). Between 25 and 50 PBMCs were tracked in each group.

### Statistical analyses

Statistical analyses were conducted using SPSS version 20.0 software (SPSS, Chicago, IL, USA). In all experiments, the mean values were compared between the groups and a p-value <0.05 was considered to be statistically significant.

## Results and Discussion

### Evaluation of efficacy of PL110 on tumor growth and the characterization of isolated PBMC population

To obtain circulating immune cells that had encountered an ICI in vivo, we injected PL110 into the tumor-engrafted mice. Three times of PL110 administrations resulted in smaller tumor volumes and weights than in the control group on the day of mouse euthanasia (tumor volumes, Control: 1.59 ± 0.37 vs. PL110: 0.18 ± 0.07 ×10^3^ mm^3^, *p* = 0.01; tumor weights, Control: 6.43 ± 1.42 vs. PL110: 0.74 ± 0.26 g, *p* = 0.01; Fig. 2). This result indicated that the immune cells in the PL110 group had the ability to kill tumor cells. We then isolated the PBMCs from each group of mice and analyzed the populations of PBMCs from the PL110 group and the control group using flow cytometry to investigate the effects of PL110 administration on the immune cell populations. Populations of both groups showed high similarities and the percentages of CD4 T cells and CD8^+^ T cells within the CD3^+^ population were observed as follows: CD4^+^/CD3^+^: Control 17.8 ± 3.7% vs. PL110 16.0 ± 1.0%, CD8^+^/CD3^+^: Control 8.0 ± 1.5% vs. PL110 6.7 ± 1.9%, PD-1/CD3^+^: Control 13.5 ± 3.7% vs. PL110 10.2 ± 1.4%, p=0.56, p=0.53, p=0.35 (Supplementary Fig. S1). No significant differences were observed. Thus, we were assured that similar types of immune cells in the PBMC populations were applied to the chip.

**Fig 2.**
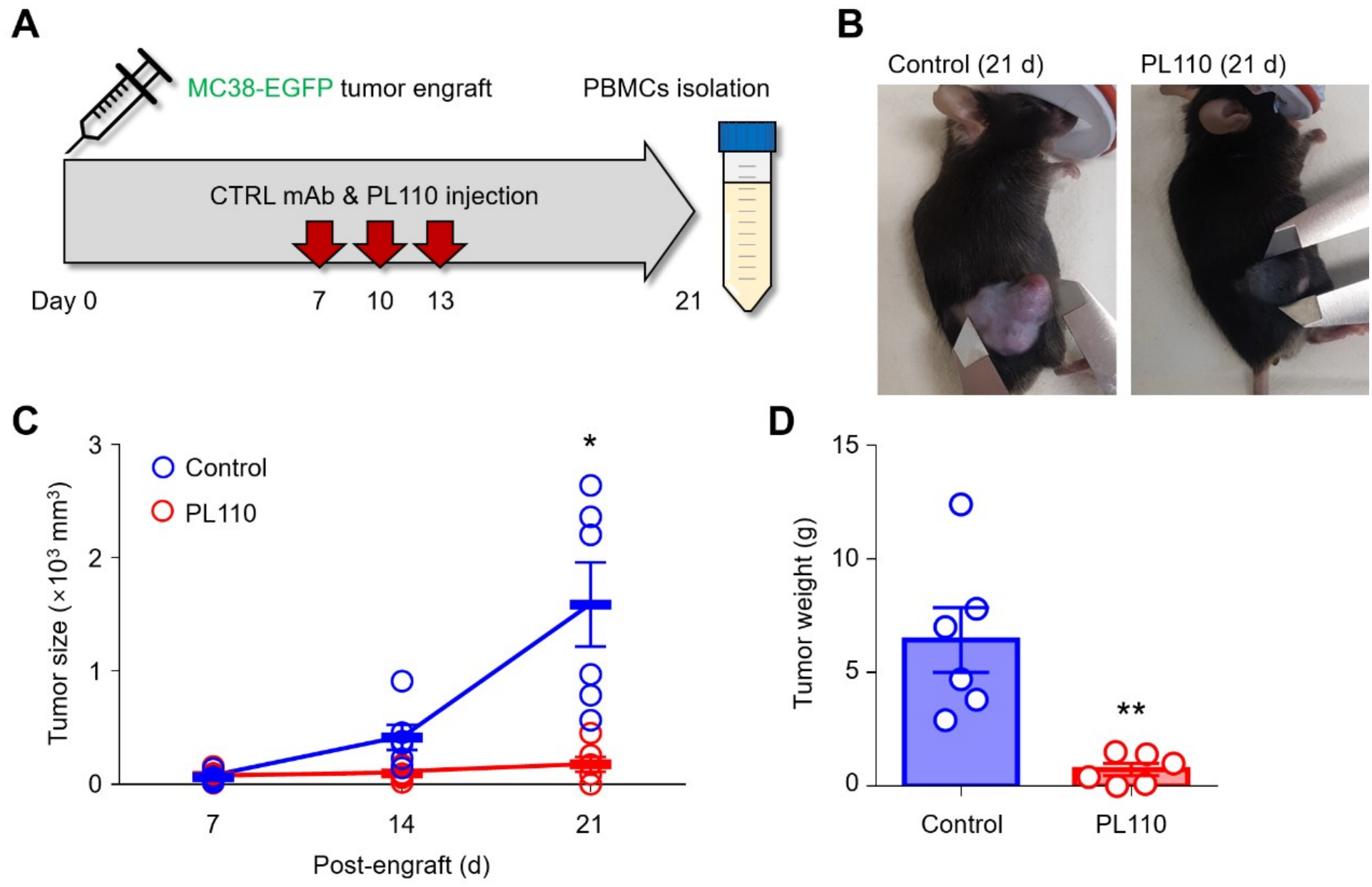
Evaluation of PL110 efficacy on tumor growth in mouse model. A. Schematic diagram of the animal study. B. Tumors at 21 days after tumor engraftment showed that PL110 had inhibitory effects on tumor growth in the mouse model. C. Significantly decreased tumor size was observed in the PL110-treated group. D. Significantly decreased tumor weight was also observed in the PL110-treated group. *p < 0.05, **p < 0.01 compared with the control group. N = 6 mice per group.

### Evaluation of efficacy of ICI on tumor growth on the chip

Before we monitored the tumor growth on the chip, we analyzed the velocities of PBMCs after the DiD labeling to recapitulate the physiologically reliable flow rates. Analyses on the PBMC trafficking showed that the velocities of PBMCs ranged from 24.56 ± 9.30 and 121.40 ± 23.48 to 289.52 ± 40.10 μm/s, when the microfluidic flow rates of the peristaltic pumps were set to 0.1, 0.2, and 0.3 rpm, respectively (Supplementary Fig. S2). We conducted the experiments under a flow rate of 0.1 rpm from the peristaltic pump because the average velocities of PBMCs with this flow rate were in the range of flow velocities of intra-tumor fluid as estimated in some previous studies (0.1 to 55 μm/s)^23-25^. We also monitored the flows of PBMCs to determine whether they kept circulating along the closed circulation loop using long-term follow-up images. Although the numbers of PBMCs decreased, some PBMCs at the edge between the channel and the chamber were detected after 24 h of circulation and confirmed that they were circulating along the circuit (Supplementary Video S1). We applied the PBMCs on the tumor-seeded chip to monitor the trends of tumor growth. In the longitudinal monitoring on the chip, less growth of tumors was observed in the PL110-isolated PBMC-applied group than in the control (Fig. 3A & Supplementary Video S2, Time × Group: p < 0.01). The sizes of tumors 34 h after PBMC application were 2.00 ± 0.21 arbitrary units (au) in the PL110 group and 4.99 ± 0.86 au in the control group and the difference was significant (Fig. 3B, *p* = 0.007). TUNEL staining confirmed that 1.65 ± 0.25 cells/100 µm^2^ spheroid area were TUNEL-positive in the PL110 group and 0.64 ± 0.15 were in the control group, showing a significant difference in the cell death ratios (Fig. 3C, *p* = 0.008). These results supported that the proliferation of tumors was inhibited by the PBMCs recovered from the ICI-treated mice.

**Fig 3.**
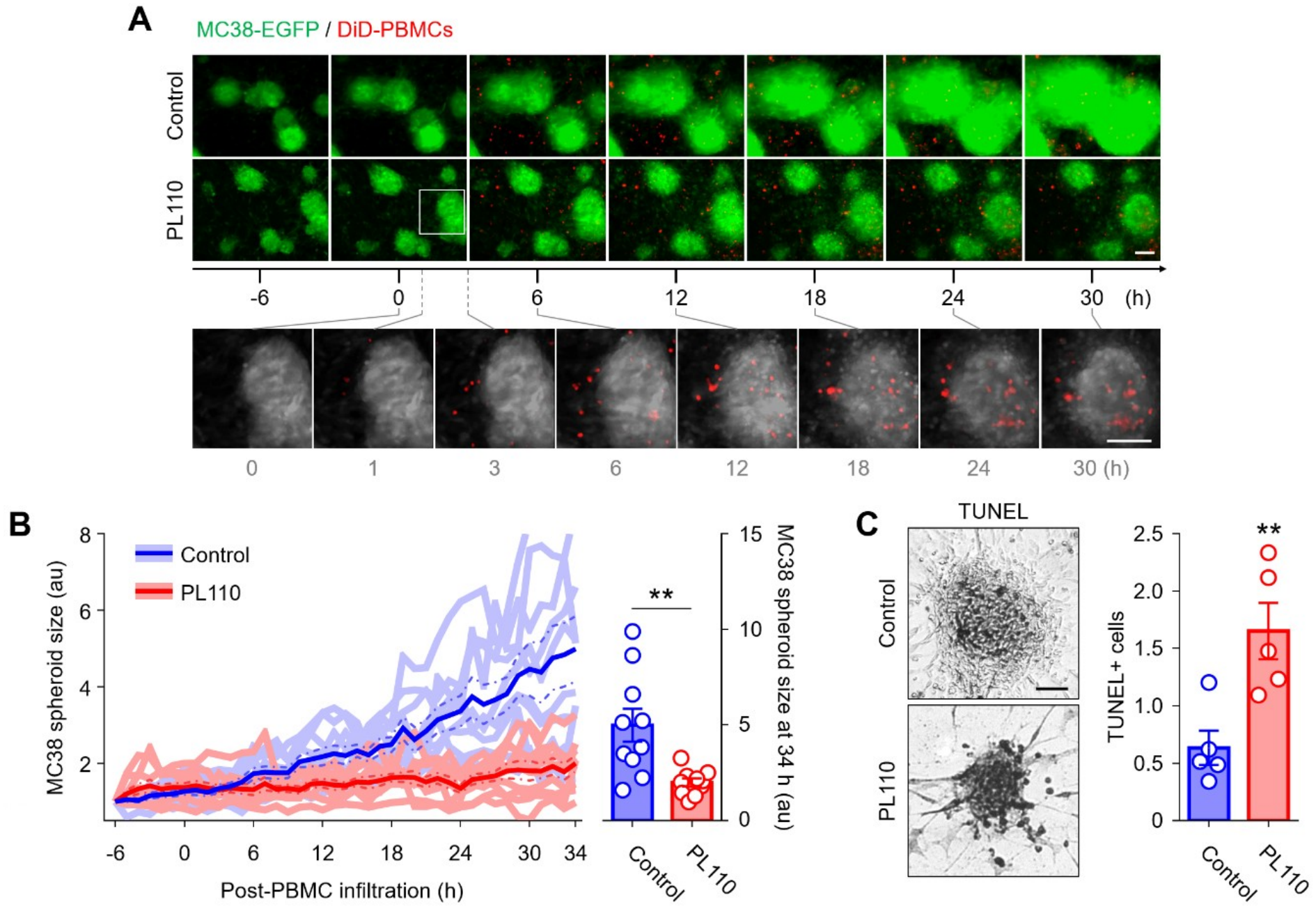
Evaluation of PL110 efficacy against tumor growth on the chip. A. Real-time images acquired during tumor spheroid culture and after the insertion of DiD-labeled PBMCs on the chip. Upper panels, MC38-EGFP spheroids (green) and DiD-labeled PBMCs (red) in the control and PL110 groups from 6 h before (−6 h) to 30 h after PBMC insertion; lower panels, magnified time series of the boxed region in the PL110 group. Scale bar = 50 μm. B. Longitudinal measurements of MC38 spheroid size over 34 h of microfluidic cultivation. Growth was lower in the PL110 group (red) than in the control group (blue) (Time × Group, p < 0.01); faint lines show individual spheroids and bold lines the group means. The bar graph shows spheroid size at 34 h after PBMC application, which was significantly smaller in the PL110 group. **p < 0.01. C. TUNEL staining of MC38 spheroids after microfluidic cultivation. The number of TUNEL-positive cells was significantly greater in the PL110 group than in the control group. **p < 0.01. In B, each faint line is one spheroid, the bold line the group mean, and each symbol in the bar graph one spheroid (n = 10 spheroids per group). In C, each symbol is one spheroid (n = 5 spheroids per group).

### Quantification of interactions between immune and tumor cells on the chip

We next analyzed the interactions of immune and tumor cells by measuring the durations of engagement of PBMCs and tumor cells. Average times of PBMC and tumor cell engagement were quantified using real-time monitoring data of both control and PL110 groups (Fig. 4A & Supplementary Video S3). Compared with the control group, the average times of interactions of immune and tumor cells were significantly longer in the PL110 group (Control: 7.30 ± 2.12 vs. PL110: 16.42 ± 2.07 h, *p* = 0.003; Fig. 4B), although the latency times until the first contact of PBMCs on the spheroids did not differ between the groups (Control: 8.37 ± 2.76 vs. PL110: 6.47 ± 1.35 h; Fig. 4D). We then tracked and quantified the distances of movement of PBMCs that contacted the surfaces of tumor spheroids. Average moving distance of the PL110 group was significantly greater than that in the control group (Control: 63.02 ± 20.54 vs. PL110: 127.25 ± 15.81 μm, = 0.014; Fig. 4C). However, the total moving distances of PBMCs of both groups were not significantly different (Control: 313.5 ± 23.30 vs. PL110: 316.1 ± 17.09 μm; Fig. 4E) and this can be interpreted that immune cells recovered from ICI-treated mice retained the capacity to interact with tumor cells. However, this interpretation remains as the assumption because no in-depth analysis of the function of immune cells has been made in the current study.

**Fig 4.**
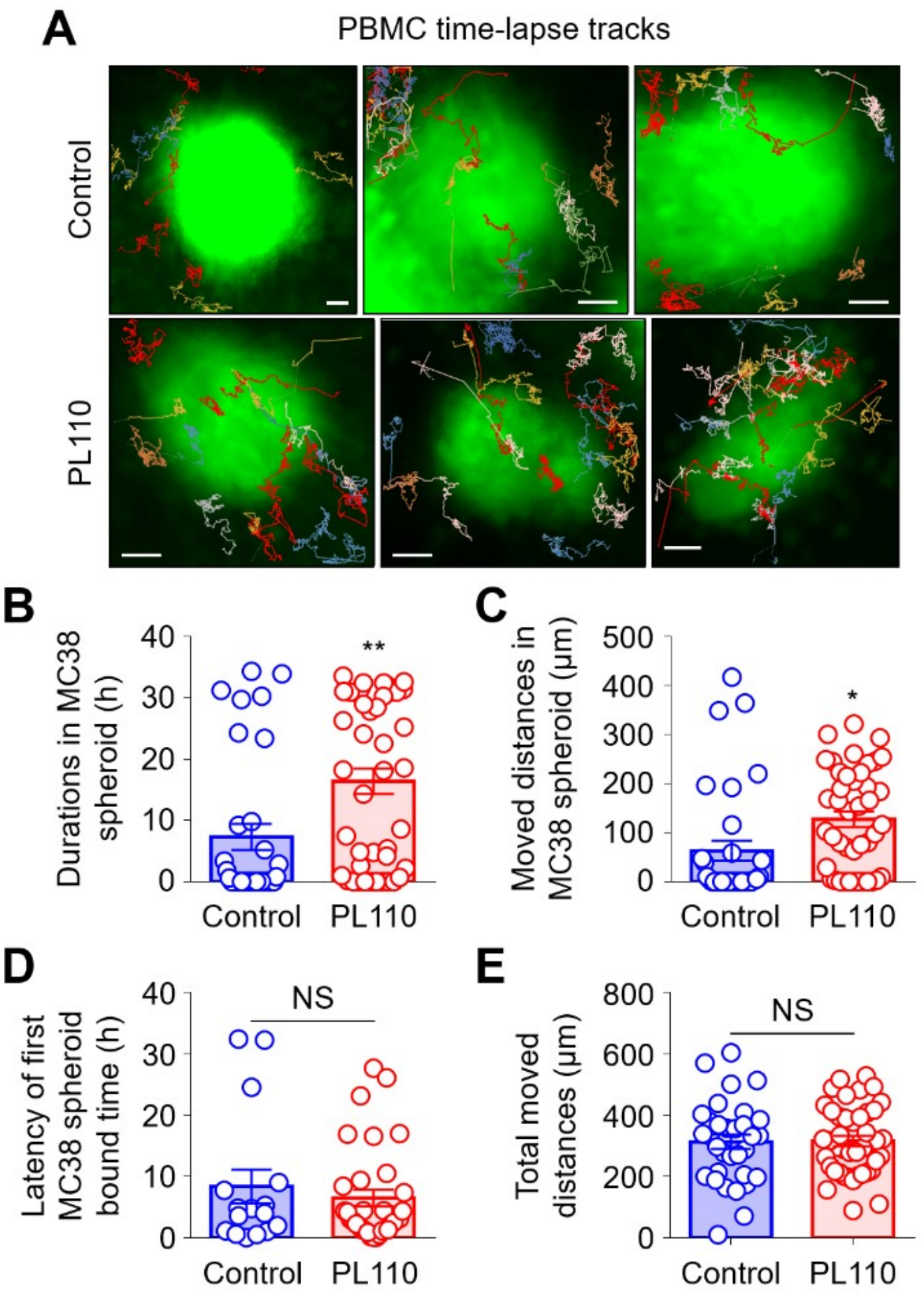
Quantification of interactions between immune and tumor cells on the chip. A. Time-lapse trafficking images of PBMCs on the MC38-EGFP spheroids were analyzed. Scale bar = 50 μm. B. Average durations when PBMCs were localized on the MC38 spheroids significantly increased in the PL110 group (**p < 0.01) compared with the control group. C. In the PL110 group, the distances that PBMCs moved on the spheroids were significantly increased (*p < 0.05). D, E. No significant differences in latency times of PBMCs’ first contact with the spheroids and the total moved distances of PBMCs were observed. In B–E, each symbol is one tracked PBMC.

## Conclusion

In this study, PBMCs isolated from ICI-treated tumor-bearing mice inhibited the growth of MC38 spheroids in a perfused *ex vivo* microfluidic system, and did so while behaving measurably differently from control PBMCs. They remained engaged with the spheroid surface for roughly twice as long and travelled about twice as far across it, whereas their total path length and the time taken to make first contact were unchanged. The difference therefore lay not in how much the cells moved or how readily they arrived, but in what they did once they reached the tumor.

We read this as a functional imprint of *in vivo* checkpoint blockade carried by circulating immune cells, and that reading has become more rather than less plausible since these experiments were performed. The functional state of circulating lymphocytes is now known to track clinical benefit from ICIs across several tumor types^29-32^, and the need for *ex vivo* models incorporating circulating rather than tumor-resident immune cells was stated explicitly in the same period^44^. What the present system adds is the nature of the measurement. Blood-based functional assays generally report killing, cytokine release or activation markers in bulk; here the readout is the physical behavior of individual cells at the tumor surface under flow, which is closer to the event that checkpoint blockade is thought to restore.

Imaging-based readouts of this kind have since become central to the tumor-on-chip field, and are now obtained at a scale and degree of automation well beyond what was used here. Cooperative behavior between cytotoxic T cells during spheroid killing has been resolved by tracking many spheroids in parallel with probabilistic modelling^40^; automated pipelines map apoptosis in space and time across 3D co-cultures and score immune-cell activity without manual intervention^45,46^; standardised droplet-based protocols run tens of parallel realisations on a single chip^47^; and a patient-derived lung tumor-on-chip detected reactivation of T cell cytotoxicity within 4 h of anti-PD-1 injection, with deep learning applied to immune-cell trajectories alone able to separate responding from non-responding co-cultures^39^. The manually tracked measurements reported here are an early and much smaller instance of the same approach, and any extension of this work should adopt those automated methods.

Several limitations bear directly on how far the present result can be taken. First, although no free antibody was added to the circulating medium, we cannot exclude that PL110 bound to the surface of the isolated PBMCs was carried into the chip; the observed difference may therefore reflect residual antibody rather than, or in addition to, a durable change in cell state. Distinguishing these possibilities would require blocking or washout controls, or a delay between harvest and application. Second, the PBMCs were characterised only by surface CD3, CD4, CD8 and PD-1 staining, which showed no difference in population composition between the groups; the altered behavior is therefore inferred from the tracking data alone and is not demonstrated at the transcriptional or functional level. We use “ICI-exposed” rather than “primed” throughout, since priming in its strict sense denotes the activation of antigen-inexperienced naive T cells, which we did not assess. Third, the device is made of PDMS, which adsorbs small molecules and antibodies, and later platforms have been constructed from alternative materials for this reason^44^. Fourth, the chip contains no endothelial barrier, so the adhesion and extravasation steps that precede immune-tumor contact *in vivo* are bypassed, whereas vascularised models now reproduce them^48-51^. Fifth, the control distributions in Fig. 4B and 4C are visibly bimodal, with one cluster of PBMCs that disengaged quickly and a second that remained; a difference in means does not describe such a distribution well, and the comparison should be read with that in mind. Sixth, spheroids in the control chips tended to aggregate, so we cannot exclude that part of the difference in engagement duration reflects the physical arrangement of the spheroids rather than the state of the immune cells. Finally, the experiments used a single tumor model, a single antibody and a small number of spheroids, with tracking performed manually; the findings should be regarded as an initial observation rather than a validated assay.

We did not attempt to recapitulate lymphoid organs or stromal compartments within the device. Experiments including stromal cells and additional matrix components such as collagen I and Matrigel gave inconsistent results that we were unable to interpret properly, and the system was therefore kept as simple as possible. Identifying the minimal set of components sufficient to evoke a measurable immune-tumor response remains a worthwhile problem^13,14^: a platform with many integrated organ compartments is harder both to assemble and to read, and the appropriate level of complexity depends on the question being asked.

A system as simple as ours cannot resolve the mechanisms of checkpoint blockade. It can, however, ask one narrow question clearly. Immune cells that had encountered an ICI only inside a living animal, and that were recovered from blood rather than from the tumor, behaved measurably differently toward tumor cells once placed in an *ex vivo* flow system. If that difference proves robust and attributable to cell state rather than to carried-over antibody, the behavior of circulating immune cells on chip would be worth developing as a pharmacodynamic readout of checkpoint blockade — one that requires a blood sample rather than a biopsy.

## Supporting information

Supplementary Video S1. Circulating PBMCs in the closed circulation circuit

Supplementary Video S2. MC38-EGFP spheroid growth after PBMC application, control vs PL110

Supplementary Video S3. Tracking of individual PBMCs on MC38 spheroids

## Acknowledgments

This work was supported by a grant from the Basic Science Research Program through the National Research Foundation of Korea (NRF) funded by the Ministry of Education (2016R1D1A1A02937258, 2019R1I1A1A01063116).

## Conflicts of Interest

There are no conflicts to declare.

## Supplementary Information

Supplementary Fig. S1. Flow cytometry analysis of the PBMC populations isolated from the control and PL110 groups.

Supplementary Fig. S2. Assessment of PBMC velocities in the cell culture chamber at peristaltic pump flow rates of 0.1, 0.2 and 0.3 rpm.

Supplementary Video S1. Confirmation that PBMCs continued to circulate through the closed circulation circuit driven by the peristaltic pump.

Supplementary Video S2. Time-lapse recording of MC38-EGFP spheroid growth on the chip after application of PBMCs from the control and PL110 groups.

Supplementary Video S3. Time-lapse recording and trajectory tracking of individual PBMCs on MC38 spheroids in the control and PL110 groups.

*Supplementary figures and videos are provided as separate files*.

## Notes

### Competing Interest Statement

The authors have declared no competing interest.

