## Supplemental Data 1 for "Circulating immune cells from anti-PD-L1-treated tumor-bearing mice show altered engagement with tumor spheroids in a perfused *ex vivo* microfluidic system"


#### Supplementary Figures

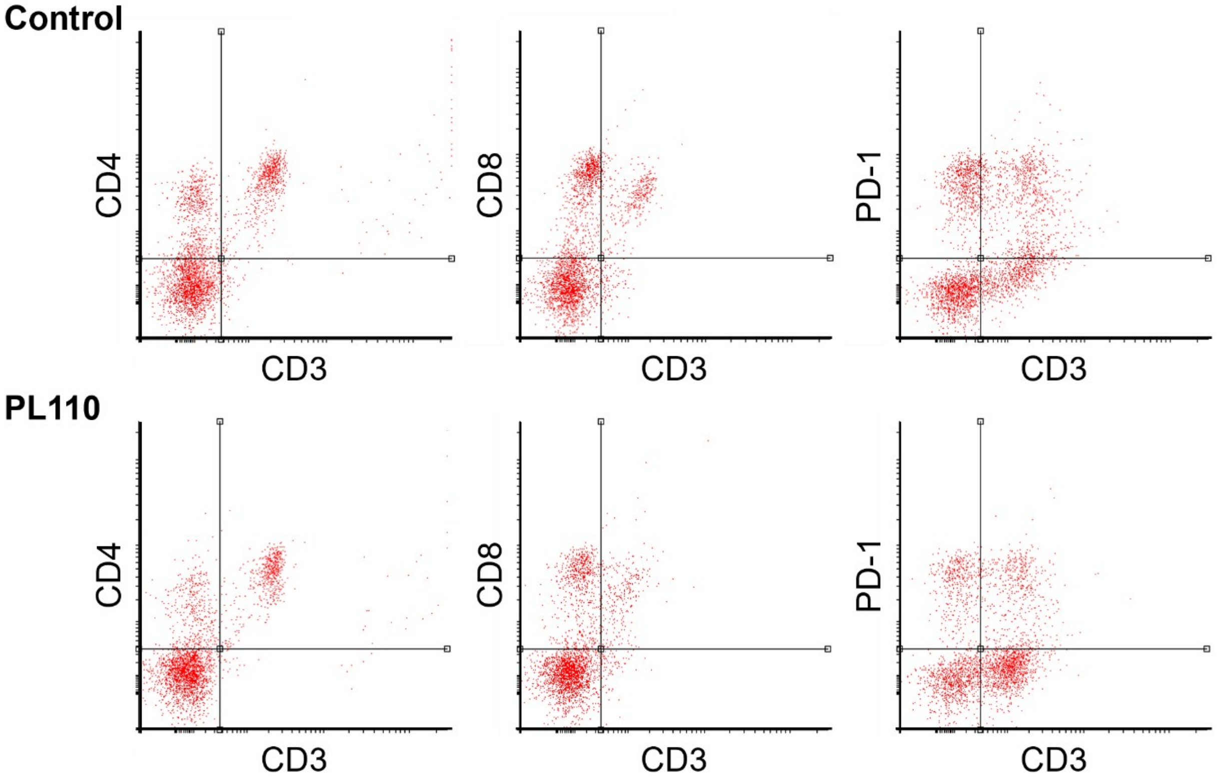


**Supplementary Fig. S1.** Population of PBMCs was analyzed with flow cytometry. No significant differences in CD marker expression were observed between the control and PL110 groups.

**A**

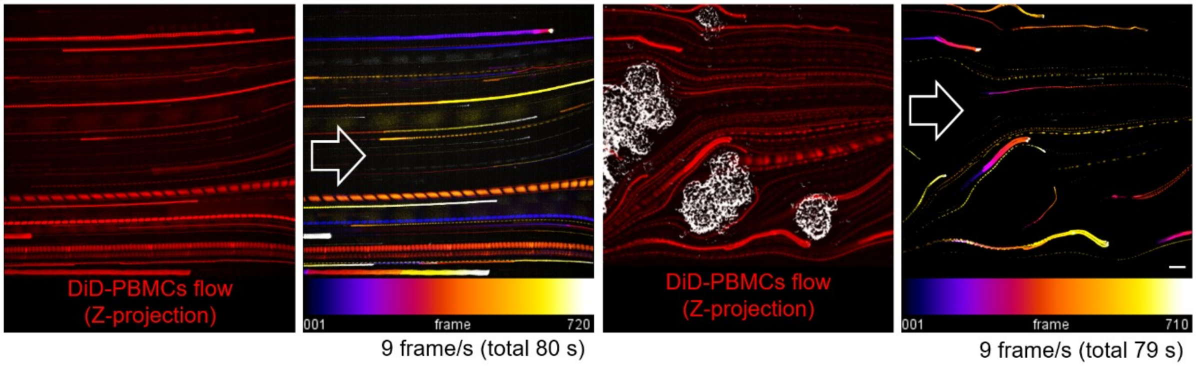


**B**

| Speed (rpm) | PBMC velocity on chamber (μm/s) |
| --- | --- |
| 0.1 | 24.56 ± 9.30 |
| 0.2 | 121.40 ± 23.48 |
| 0.3 | 289.52 ± 40.10 |

**Supplementary Fig. S2.** Assessment of the velocities of PBMCs in the cell culture chamber at peristaltic pump flow rates of 0.1, 0.2 and 0.3 rpm.

### Supplementary Videos

*The following videos are provided as separate MP4 files. They were recovered from the original time-lapse recordings of this study; a representative still frame of each is reproduced below.*

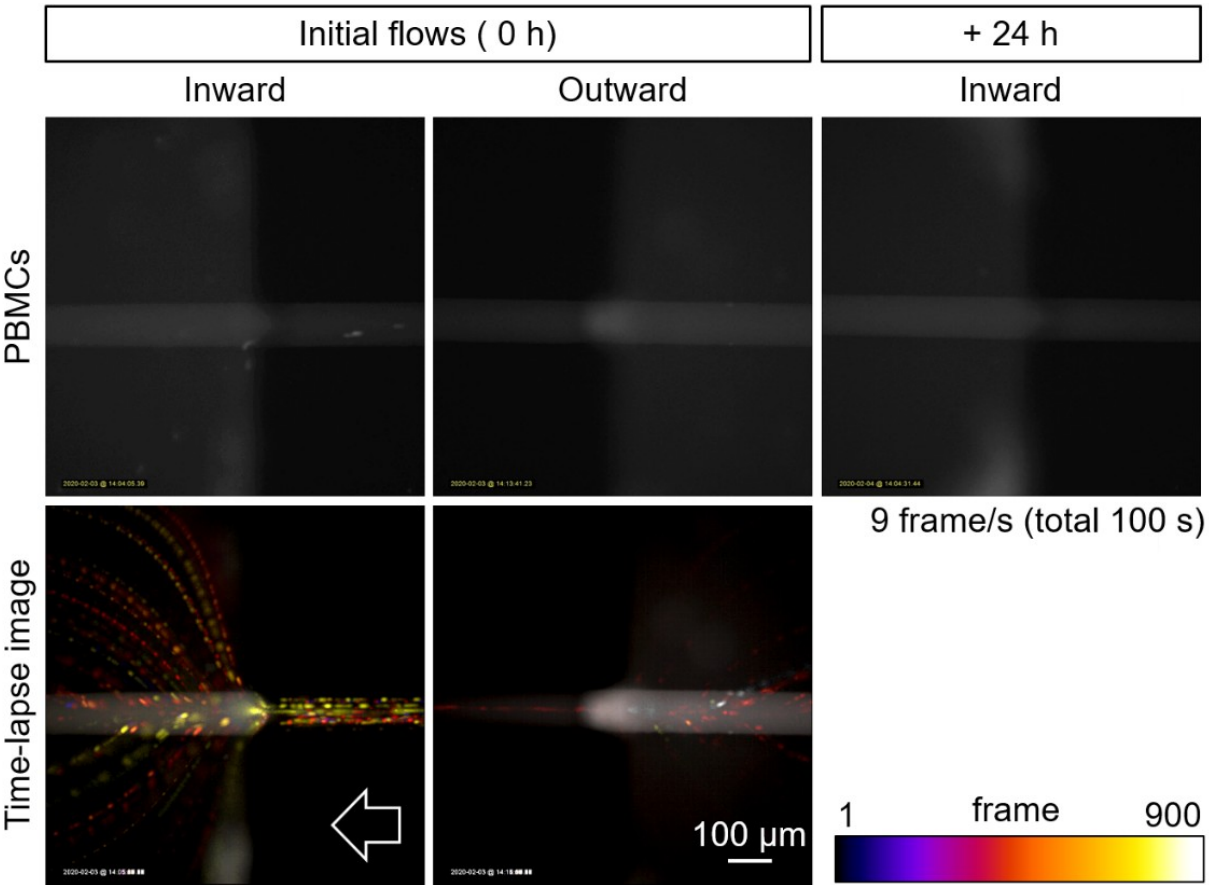


**Supplementary Video S1.** Confirmation of circulating PBMCs in the closed circulation circuit driven by the peristaltic pump. PBMCs were observed in the inward and outward channels at the time point of PBMC insertion, and in the inward channel after 24 h of circulation. Left, initial flow (0 h), inward channel; middle, outward channel; right, +24 h, inward channel. 900 frames played at 9 frames/s (total 100 s). Scale bar = 100 μm.

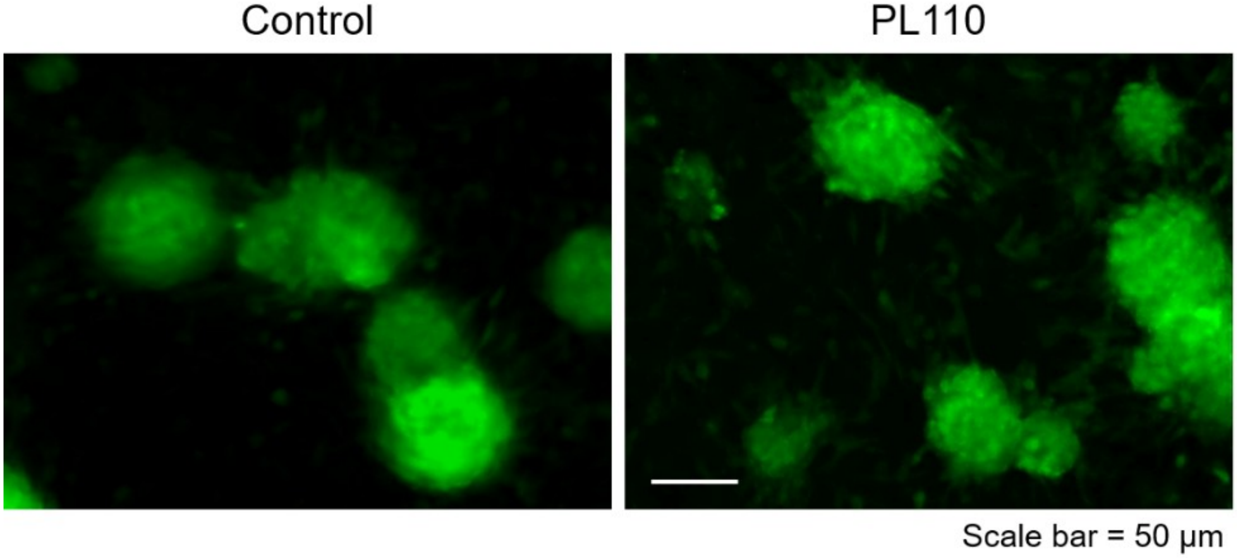


**Supplementary Video S2.** Time-lapse recording of MC38-EGFP spheroid growth on the chip after the application of PBMCs isolated from the control (left) and PL110 (right) groups, from 6 h before (−6 h) to 34 h after PBMC infiltration. Scale bar = 50 μm.

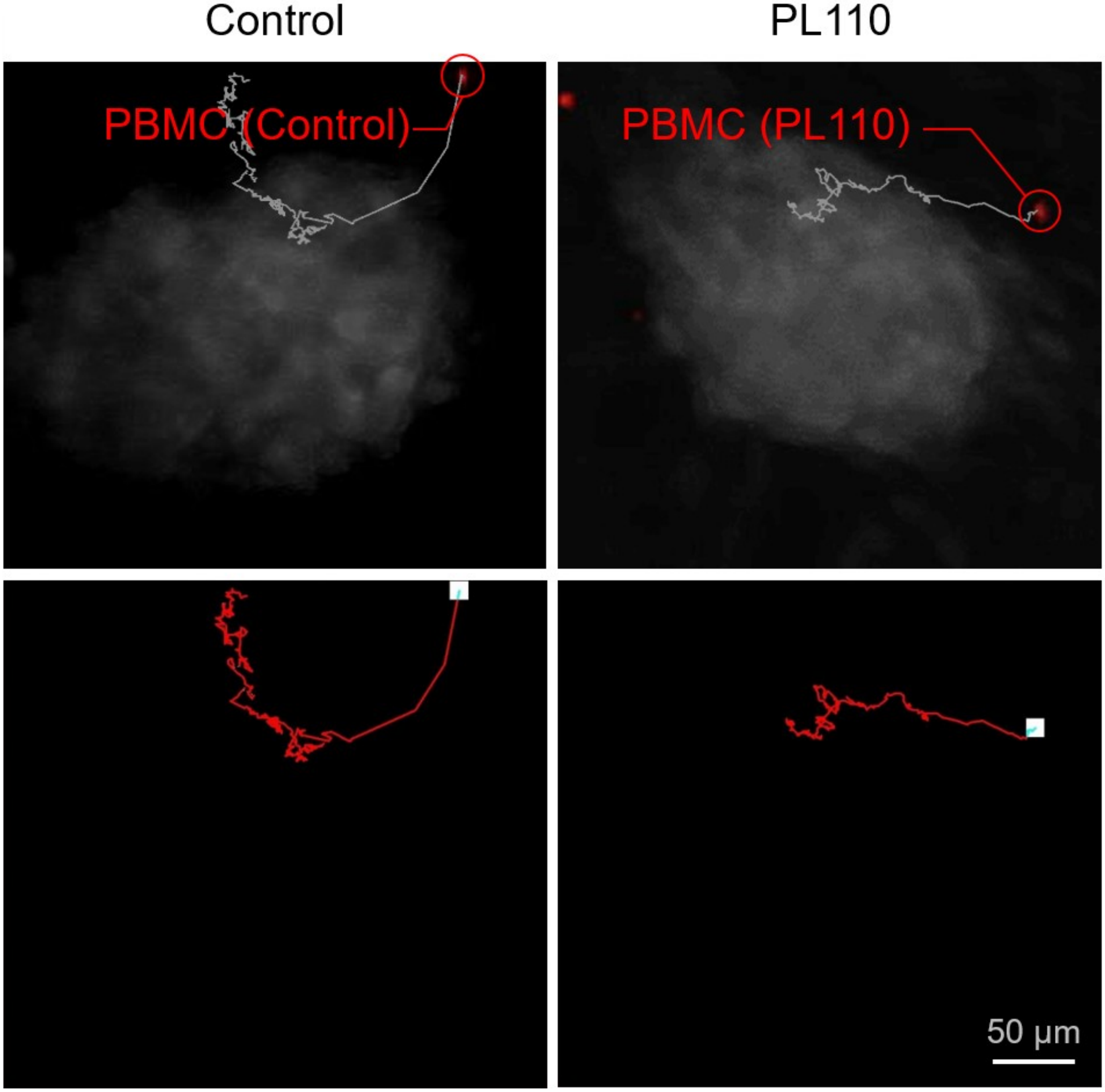


**Supplementary Video S3.** Durations and moving distances of individual PBMCs were tracked and measured on every image extracted from the real-time imaging data. Upper panels, DiD-labeled PBMCs (red) on MC38 spheroids in the control (left) and PL110 (right) groups; lower panels, the corresponding tracked trajectory of a single representative PBMC. Scale bar = 50 μm.
